# Molecular mechanisms underlying nanoplastics-induced perturbation of vascular endothelial cadherins junctions via non-covalent interactions

**DOI:** 10.64898/2026.11.30.769614

**Authors:** Shuyu Liao, Qilong Li, Hongxia Sun, Ao Chen, Min Xu, Weigang Wang, Xiuyu Wang, Li Yao

## Abstract

Internal exposure to nanoplastics poses an emerging environmental and health risk, yet the molecular basis of nanoplastics-induced endothelial adhesion perturbation remains poorly understood. Existing studies predominantly focus on the physicochemical properties of nanoplastics alone, while the contribution of interactions within interfacial region has been largely overlooked. Using a magnetic sensing platform, we reveal that high ionic strength enhances nanoplastics-induced destabilization of vascular endothelial cadherins junctions, by compressing electrostatic repulsion and increasing contact probability. Surprisingly, the dependence of vascular endothelial cadherins junctions destabilization on nanoplastics size at the molecular-level is inconsistent with expectations based on *in vitro* studies. We identify that a curvature-match mode dominates destabilization degree via modulating van der Waals forces, obeying a geometric complementarity principle. Collectively, these findings establish interfacial non-covalent forces as a physicochemical determinant of nanoplastics-induced vascular endothelial cadherins junctions destabilization, offering a molecular-level framework for interpreting how nanoparticle properties and interfacial media conditions affect cadherin junctions stability.

## I. INTRODUCTION

The global plastics production has expanded by over 275-fold nowadays from 1,500 Gg year^−1^ in 1950 due to their versatile applications [1–3]. However, the underestimation of plastic waste results in plastic contamination, as discarded plastics fragment into micro- and nanoparticles that are eventually internalized by animals and humans through environmental exposure [4–6]. Internal exposure to plastic particles has been increasingly associated with adverse health outcomes, including immune modulation, reproductive toxicity, and cardiovascular effects [7–9]. Internal exposure to plastic particles occurs through inhalation, ingestion, dermal absorption, or injection, leading to their systemic circulation and distribution throughout the body via the bloodstream [10]. Crossing the vascular endothelial barrier is a necessary process for plastic particles to enter tissues and organs from the bloodstream. Compared with microplastics, nanoplastics possess a smaller size that facilitates their crossing of physiological barriers to pose a greater health risk [11]. Therefore, a deeper understanding of the nanoplastics internalization is an urgent need for health concerns.

In contrast to the conventional pathway of crossing the vascular endothelial barrier via micropinocytosis and receptor-mediated endocytosis, a more rapid mechanism has recently been gaining attention [12]. Nanoplastics, together with a variety of other nanoparticles such as TiO_2_, SiO_2_, and gold, have been shown to breach the endothelial adherens junctions by interfering with vascular endothelial cadherins (VEcad) homophilic interaction [13,14]. VEcad, particularly through the homophilic interaction of its extracellular domains, serves as a key molecular determinant of endothelial barrier function and vascular integrity [15,16]; its cytoplasmic tail mediates cytoskeletal remodelling and regulates contractility via interactions with linker proteins such as p120-catenin and β-catenin [17,18]. Owing to the structural heterogeneity and compositional complexity of vascular endothelial tissues, such nanoparticles-induced endothelial leakages have predominantly been investigated at the organ and organismal levels, rendering the elucidation of the underlying molecular mechanism highly challenging.

Existing studies have established that smaller, anionic nanoparticles more readily access VEcad junctions and trigger the formation of larger endothelial gaps [19–21]. The stability of VEcad junctions under nanoparticle perturbation is modulated by the collective physicochemical properties within nanoparticles-biomolecule (nano-bio) interfacial region. However, despite extensive investigations into nanoparticles-induced endothelial leakage at the cellular and organ levels, the molecular mechanism through which physicochemical properties within nano-bio interfacial region influence stability of VEcad junctions remain elusive.

Non-covalent interactions provide a dynamic and reversible framework essential for biological functions, directly governing critical processes [22–25]. Herein, we construct a well-defined system to quantitatively dissect how non-covalent forces within the interfacial region drive VEcad junctions destabilization. Measuring tens of thousands of bonds in parallel yields statistically robust force data that are difficult to obtain within a comparable timeframe using single-molecule force spectroscopy techniques such as atomic force microscopy (AFM) and optical tweezers [26–28]. Importantly, the measurement platform has been cross-validated against AFM in several biological systems, and the measured unbinding forces agree well with values reported by AFM [27–31]. We identify two determinants of nanoplastics-induced VEcad junctions destabilization: ionic strength and curvature-match. Specifically, high ionic strength promotes destabilization by compressing the electric double layer and reducing electrostatic repulsion, thereby increasing the probability of nanoplastics-junctions contact. Once the nanoplastics are within the range of short-range forces, geometric complementarity favors molecular alignment that enhances van der Waals interactions. A higher degree of curvature match increases the contact area and thus leads to more pronounced junctions destabilization. Our study sheds light on the molecular mechanisms underlying nanoplastic-induced destabilization of vascular endothelial cadherins junctions and identifies non-covalent interfacial forces as a tunable parameter for modulating nano-bio interactions. We expect the report to provide a comprehensive perspective of the biological behavior of nanoplastics, and raise awareness for all stakeholders to overcome the challenges posed by the plastic waste crisis.

## II. RESULTS

### A. Measurement principle for detecting VEcad-VEcad binding strength

VEcad exist as parallelly arranged *cis*-dimers or multimers, and establishes endothelial adherens junctions through *trans*-homophilic interactions across opposing cells to perform their adhesion functions [32,33]. To directly probe the binding strength of VEcad junction, twin VEcads were constructed as a *cis*-dimer through a well-developed Fc linker; two *cis*-dimers formed a VEcad junction in 2.5 mM calcium ion buffer, denoted as VEcad-VEcad [Parameters of VEcad are summarized in Table SI; the biological activity of VEcad dimers used in this work was verified in standard assays [34,35] (Appendix B) ]. Nanoscale polystyrene (PS) was chosen as a representative nanoplastic owing to its high resistance to degradation and its reported detection in 36% of blood samples [36,37].

One end of the VEcad-VEcad is tethered to the substrate surface via streptavidin-biotin interaction, and the other end is attached with a magnetic probe (Fig. 1). Typically, tens of thousands of magnetically labeled VEcad-VEcad are tethered to the substrate surface. The overall magnetic induction intensity (B) is measured by an atomic magnetometer [38–43]. If the PS nanoplastics dissociate the VEcad-VEcad, magnetic probes undergo disordered Brownian motion driven by centrifugal force. The randomization of magnetic moment results in a decrease of the overall B. In contrast, if the disturbed force generated by the PS nanoplastics is insufficient to dissociate the VEcad-VEcad, the binding state remains intact, and B reaches a plateau. Each force and its corresponding B are documented, and the magnitude of B is directly proportional to the quantity of intact VEcad-VEcad. Accordingly, the unbinding force of VEcad-VEcad exposed to PS nanoplastics is deduced by the varying B. The experiment to further validate this concept was carried out in the EGTA buffer (Fig. S1) [44].

**FIG 1.**
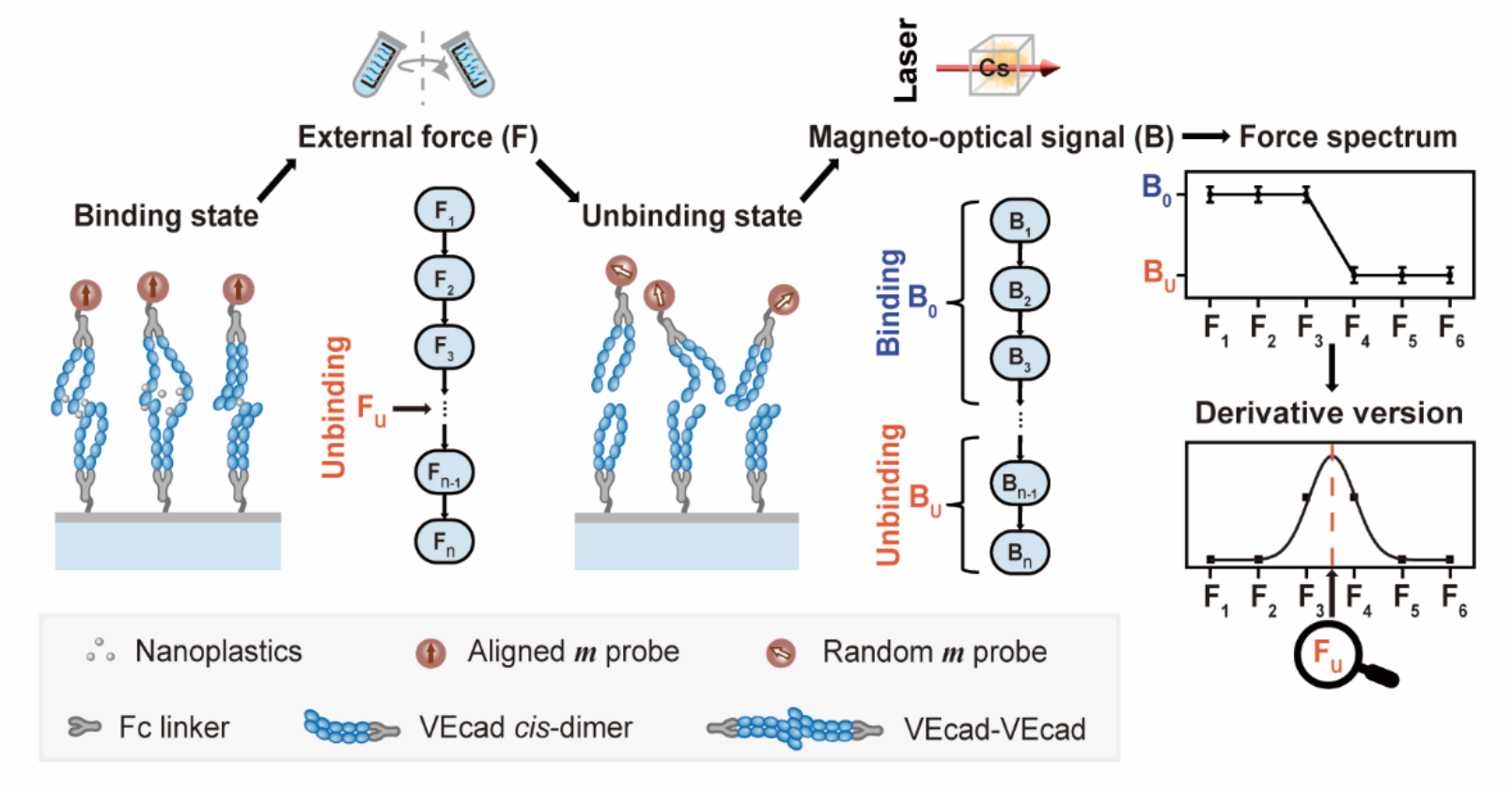
Schematic illustration of the experimental setup used for VEcad-VEcad binding strength detection based on magnetic sensing platform. F_u_, unbinding force of VEcad-Vecad; B_0_, magnetic induction intensity of binding state; B_u_, magnetic induction intensity of unbinding state; ***m***, magnetic moment.

### B. Dose determination of PS nanoplastics destabilizing VEcad-VEcad

With the detecting system established, the effective exposure dose of PS nanoplastics that induced the destabilization of VEcad-VEcad was first determined via concentration variation experiments. Significant weakening of the unbinding force was observed at doses of 10 nM and 100 nM, while lower doses exhibited negligible effects [Figs. 2(a) and 2(b)]. These results demonstrated an effective exposure dose of ∼ 6 nM for subsequent measurements [Fig. 2(c)]. The dose trials were verified using Cyanine 5 (Cy5) as alternative labels, where the amount of dissociated VEcad-VEcad was represented by fluorescence intensity [Fig. 2(d)].

**FIG 2.**
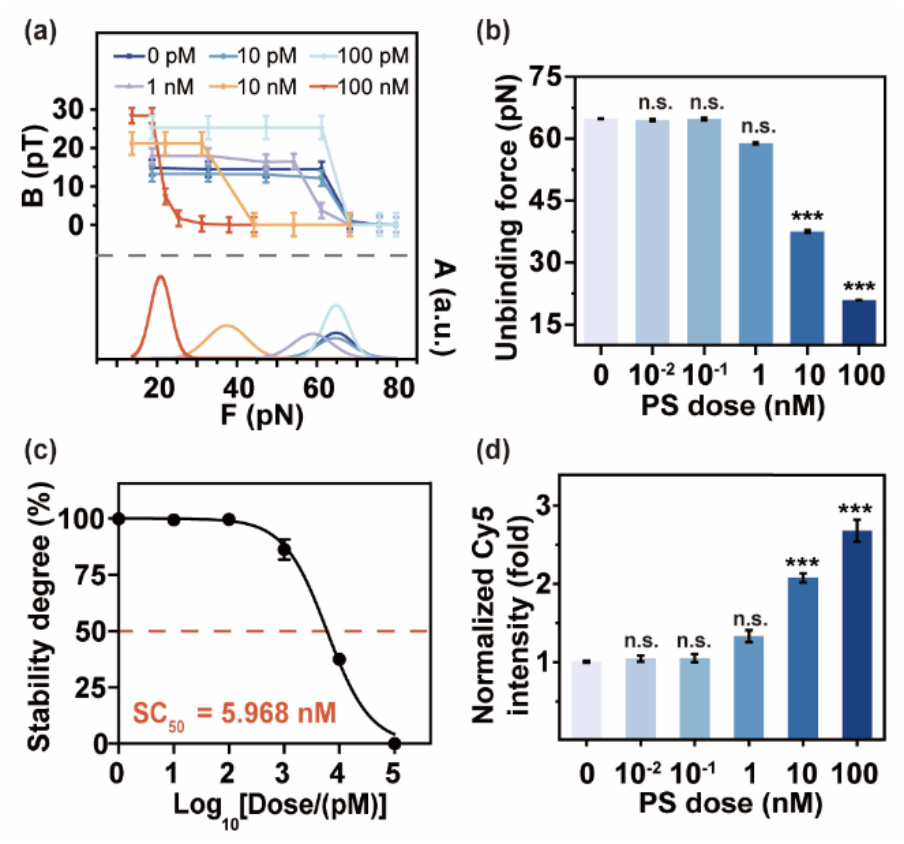
Dose determination of PS nanoplastics destabilizing VEcad-VEcad. (a) Force spectra of VEcad-VEcad binding strength in the presence of 15 nm PS nansoplastics with different doses, 0 pM (Control), 10 pM, 100 pM, 1 nM, 10 nM, and 100nM, respectively. B, magnetic induction intensity. A, relative magnetic induction intensity. (b) Semi-quantitative analysis to determine the effective dose range of PS nanoplastics. Data are expressed as mean ± SD (n = 3). One-way ANOVA followed by Dunnett’s multiple comparison tests, \*\*\**P* < 10^−3^, significant difference compared to control; n.s., non-significant difference compared to control. (c) Half-maximal stability degree concentration (SC_50_) for effective exposure dose determination. Normalized relative stability degree as a function of the exposure dose; stability degree (%) = (Unbinding force)_PS_/(Unbinding force)_Con_. Con, in the absence of PS nanoplastics; PS, in the presence of PS nanoplastics. SC_50_= 5.968 nM. (d) Semi-quantitative analysis to determine the effective dose. Data are expressed as mean ± SD (n = 3). One-way ANOVA followed by Dunnett’s multiple comparison tests, \*\*\**P* < 10^−3^, significant difference compared to control; n.s., non-significant difference compared to control.

### C. Curvature-match mechanism of PS nanoplastics destabilizing VEcad-VEcad

Nanoparticles-induced gaps are governed not only by the dose-dependent interaction frequency, but also by the individual interaction strength. Evidence from *in vitro* studies shows that the extent of endothelial barrier gap formation decreases with increasing nanoparticle size [19–21] (Fig. 3). Meanwhile, gap area is also associated with a reduction in interacting surface area, reflecting the limited entry of larger nanoparticles into endothelial intercellular spaces [45]. This prompted us to investigate how the balance between the intrinsic properties of nanoparticles and interfacial physicochemical factors regulates VEcad-VEcad destabilization.

**FIG 3.**
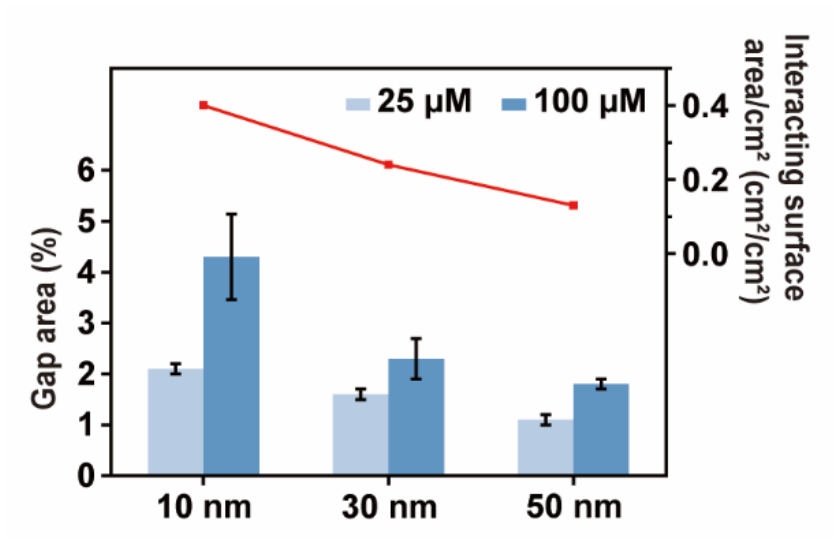
*In vitro* studies indicated that endothelial barrier gap area depends on nanoparticle size and/or surface area available for interaction. Adapted with permission from Ref.[45]. Copyright 2017, American Chemical Society.

The interacting surface area between two interfaces depends on the degree of curvature matching. The extent of the curvature matching is determined by the size ratio in nano-bio system. Here, we presented mathematical equations to describe individual VEcad-VEcad destabilization degree under nanoparticles perturbation, being related to size-ratio, to characterize the contribution of interfacial geometric characteristic. Size-ratio ( ξ) between PS nanoplastic and VEcad-VEcad can be expressed as,

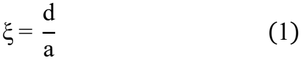

where d refers to the hydrodynamic diameter of PS nanoplastic; a refers to the theoretical diameter of VEcad-VEcad. The length of VEcad dimers is 30 ∼ 40 nm, and the length of VEcad-VEcad is around 70 nm [44]. Based on the dimensions of biomolecules, we selected PS nanoplastics of four different sizes to achieve a non-monotonic size-ratio trend. As PS nanoplastics bearing different sizes possess distinctive curvature to VEcad-VEcad, we further defined the nano-bio contact mode under the corresponding curvature-match degree (Fig. 4). PS nanoplastics within the preference curvature range perceive protein as being of equal dimension and interact like ligand-receptor, making VEcad-VEcad a full area to participate in interaction [46]. Clearly, the interacting surface area of nano-bio interaction decreases when their size difference increases, where they contact each other in a dot-to-surface or surface-to-dot mode. Notably, the interacting surface area proved to be the primary factor regulating gap area at the molecular level. The destabilization degree of VEcad-VEcad represented by the unbinding force was observed to increase proportionally with the increase of the interacting surface area throughout four tested PS nanoplastics (Figs. 5 and S3).

**FIG 4.**
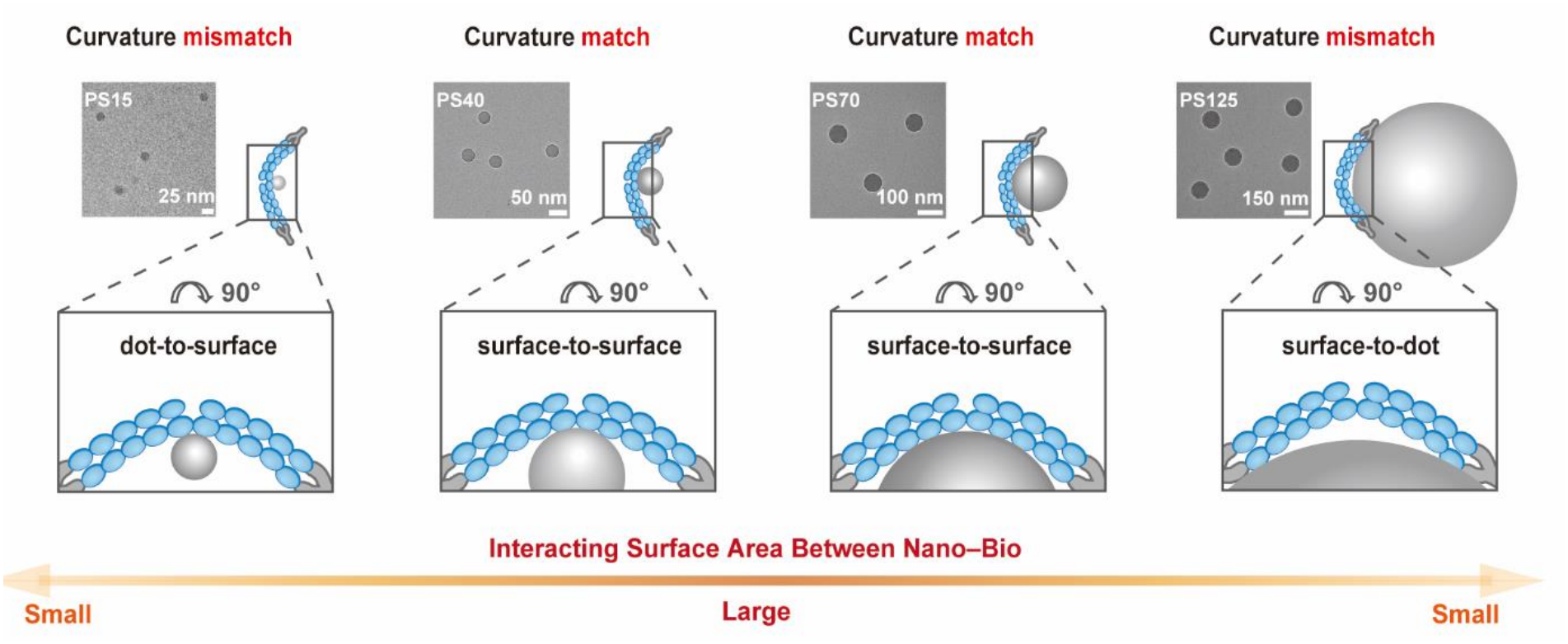
Schematic illustration of the nano-bio contact mode under the corresponding curvature-match degree. PS15 (15 nm), PS40 (40 nm), PS70 (70 nm), and PS125 (125 nm) are monodispersed as indicated by transmission electron microscopy, and their hydrodynamic diameter distribution were shown in FIG S2 and Table SII. Higher curvature-match degree follows larger interacting surface area.

**FIG 5.**
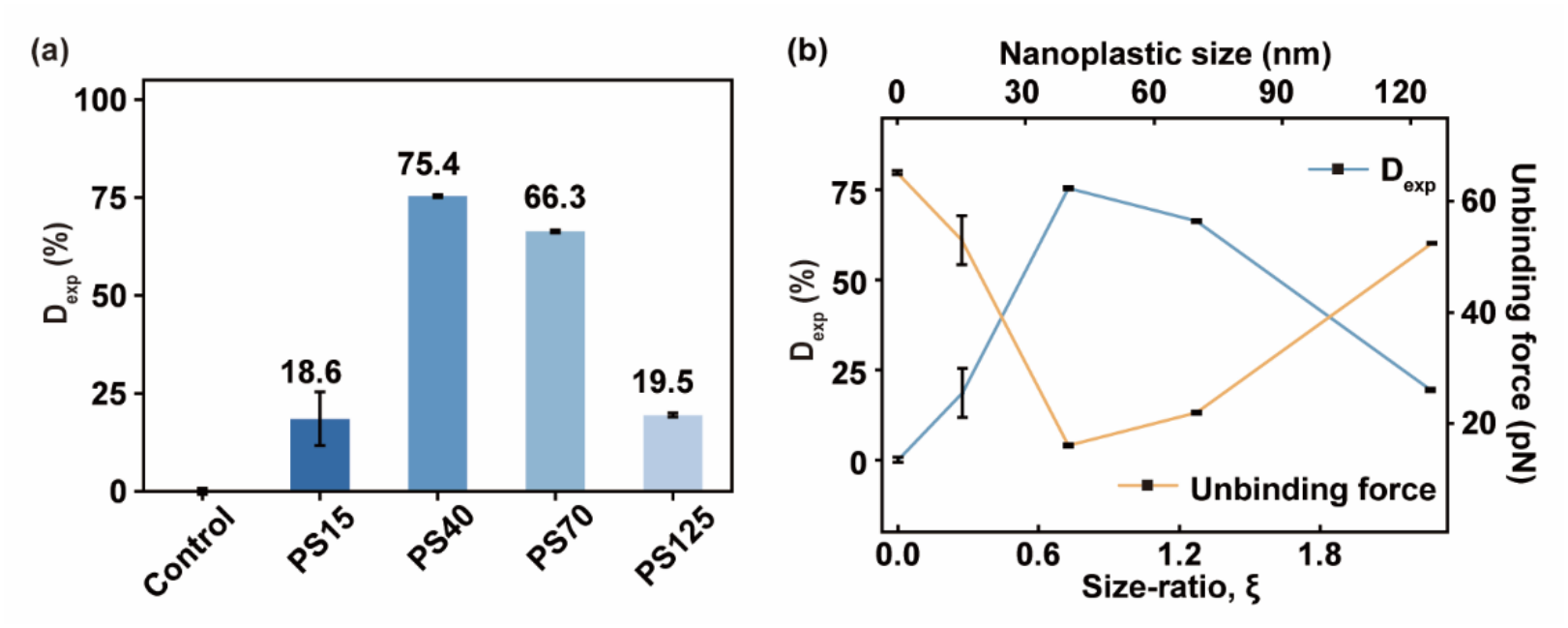
Similar dimensions enhance curvature matching, leading to more pronounced destabilization. (a) Destabilization degree of VEcad-VEcad in the presence of PS nanoplastics with different sizes. D_exp_(%) = [ (Unbinding force)_PS_/(Unbinding force)_Con_]%. Con, in the absence of PS nanoplastics; PS, in the presence of PS nanoplastics. (b) Bottom-left axis, size ratio as a function of D_exp_. Top-right axis, PS nanoplastics size as unbinding force of VEcad-VEcad.

These findings point to a variable that previous studies have not systematically resolved: most measurements used a single particle size, so absolute size and the size-ratio remained inseparable. We therefore developed a model to capture the contribution of interfacial geometry, at the molecular level, adapting the mismatch-energy term of the Helfrich membrane-elasticity model as an effective geometric penalty [47]. The destabilization degree (D_mod_ ) of VEcad-VEcad obeys the equation, inspired by the mismatch-energy term in the Helfrich model [47]. The destabilization degree (D_mod_) of VEcad-VEcad obeys the equation,

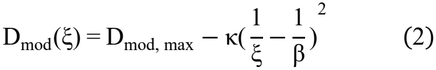

where D_mod, max_ is the theoretical maximum destabilization degree achievable when the curvature of nanoplastics matches the preference curvature of VEcad-VEcad (when ξ = d_pref_/a); κ is the mismatch-sensitivity constant; β is the optimal size-ratio (d_pref_/a); (Detailed derivation is supplemented in the Appendix G). The empirical fit is bell-shaped and single-peaked, consistent with the downward-curving profile of the model near its maximum. We defined the size-ratio within the full width of the half-peak of the fitting curve as the effective interval [ξ ∈ (0.52, 1.63)], suggesting a pronounced destabilization of VEcad-VEcad induced by PS nanoplastics (D_exp_ of VEcad-VEcad > 50%) (Fig. 6).

**FIG 6.**
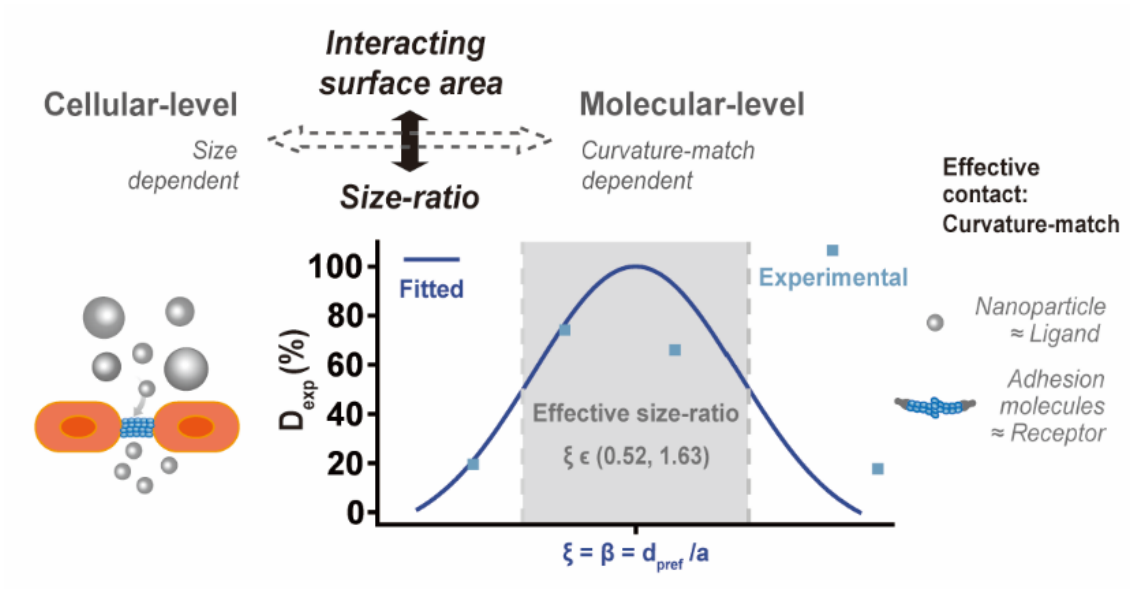
Size-ratio and interacting surface area acts as a bridge between cellular-level and molecular-level. Destabilization degree of VEcad-VEcad as a function of size-ratio (ξ) (fitting curve of experimental data); the grey dashed vertical line indicates the interval boundary of the size-ratio (0.52 ∼ 1.63) for effective destabilization.

### D. Ionic strength regulates PS nanoplastics induced VEcad-VEcad destabilization via Debye screening

Surface chemistry of nanoplastics and the physicochemical parameters of suspending media shape the local chemical environment, which is another important physicochemical property within interfacial region [48,49]. Although surface modifications tailor properties such as hydrophilicity/hydrophobicity and steric hindrance at the interface, the type and density of these modifications dictate the atomic contributions to vdW forces and risk introducing unintended specific interactions, both of which complicate the attribution of local chemical environment [50–52]. In contrast, modulating the media composition offers an approach to isolate the contribution of the local chemical environment as an independent characteristic to nanoplastics-induced VEcad-VEcad destabilization. We modulated the pH, solvent permittivity/water structure, and ionic strength of the buffer using hydrochloric acid, urea, and sodium chloride, respectively, to perturb, the ionization state of the nanoplastics, the Debye screening length, and the bulk dielectric/hydrogen-bonding environment (Fig. 7).

**FIG 7.**
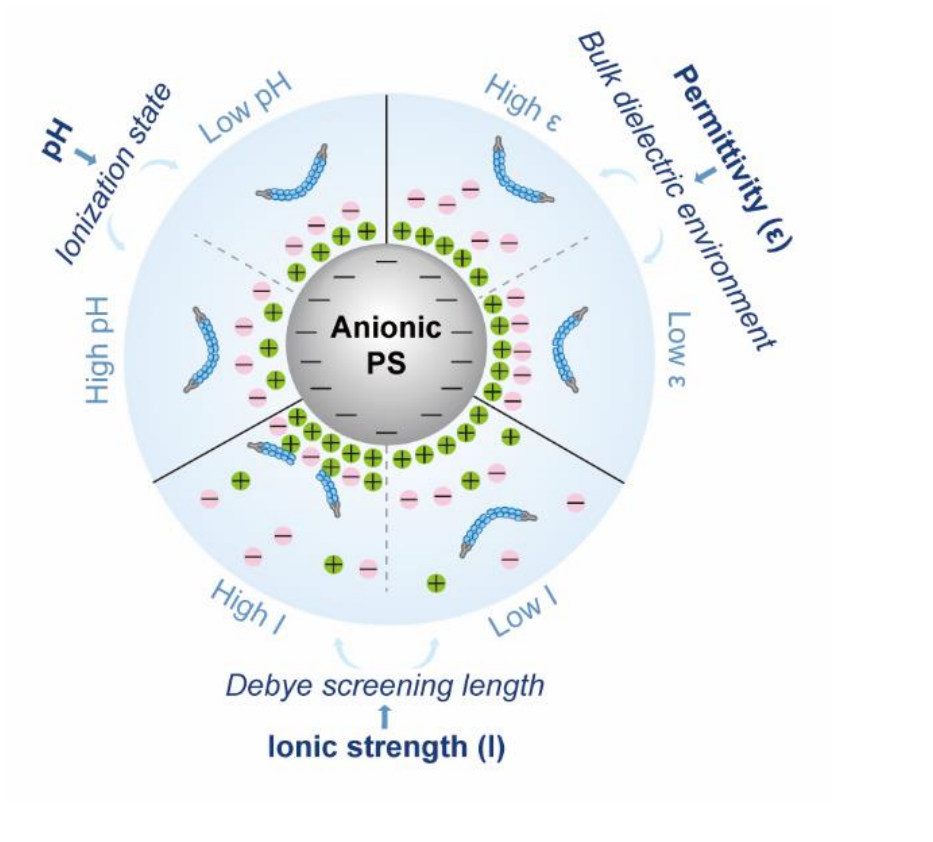
Schematic illustration of remodeling of the local chemical environment. Green circle: cation. orchid circle: anion.

Nevertheless, such solvent tuning inherently exerts concurrent influence over the intrinsic stability of VEcad-VEcad. For our initial exploration, we detected the unbinding force of VEcad-VEcad without adding PS nanoplastics as background values [Figs. S4 (a), (b), and (c)]. We observed that, under similar surface charge (zeta potential) variation of nanoplastics, although pH and permittivity also modulated destabilization, the effect of ionic strength was the largest among the three tested perturbations [Figs. 8(a), S4 (d), (e), and (f); Tables S(III), S(IV), and S(V)]. The pattern is consistent with a DLVO-type mechanism in which electrostatic repulsion and van der Waals attraction jointly regulate junction stability [54]. Across five ionic-strength levels (0/5/25/50/150 mM), increasing NaCl shortened the Debye length and compressed the electrical double layer, thereby screening net electrostatic repulsion; we attribute the enhanced junction destabilization to an increased contact probability between VEcad-VEcad and nanoplastics (Figs. 8(b), 8(c), and S5).

**FIG 8.**
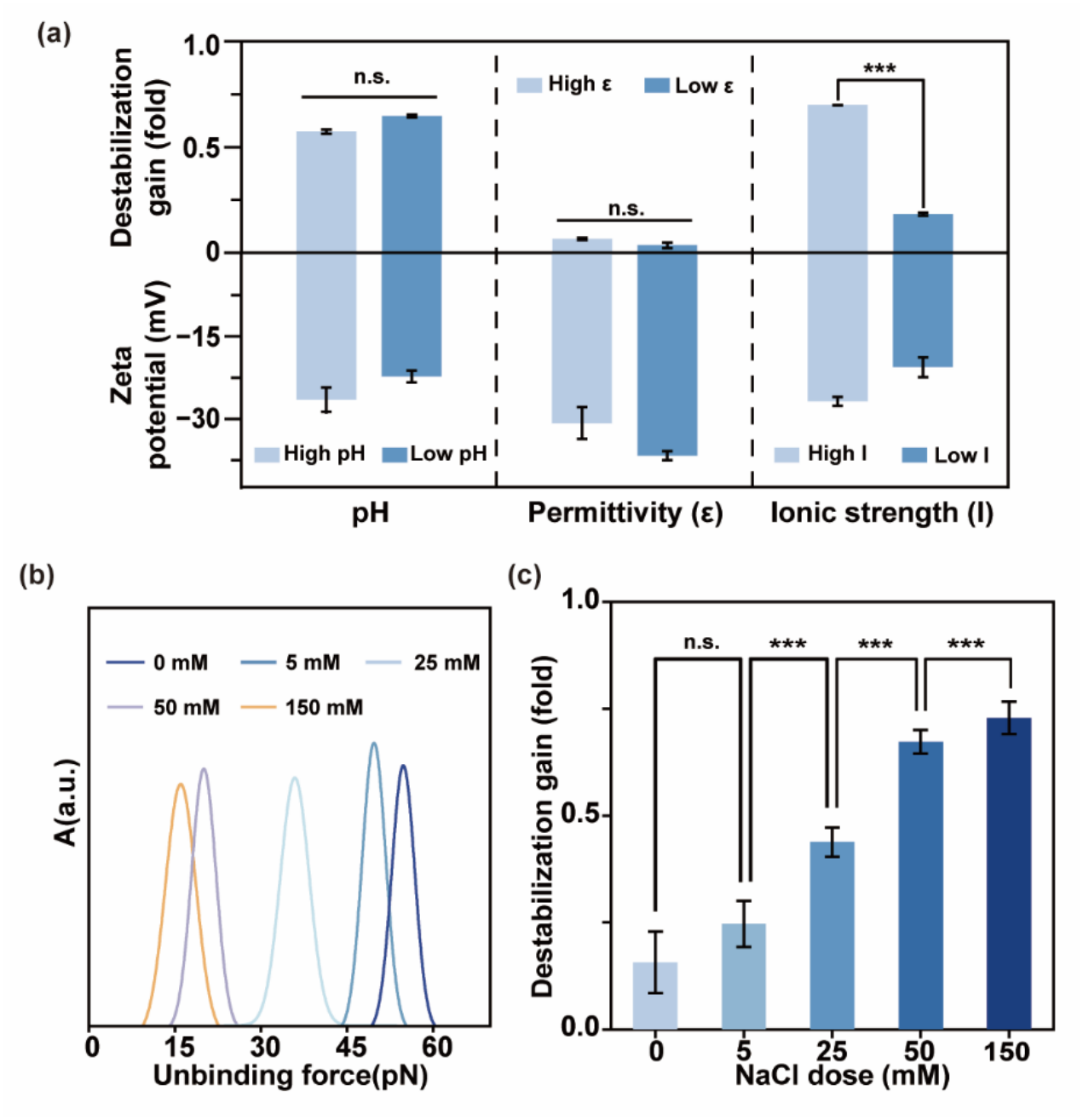
Sensitivity of PS nanoplastics-induced VEcad-VEcad destabilization to ionic strength. (a)Semi-quantitative analysis of VEcad-VEcad destabilization gain in different local chemical environments. Both high and low pH > isoelectric point of VEcad. Data are expressed as mean ± SD (n = 3). Two-tailed t-tests, \*\*\**P* < 10^−3^. Destabilization gain, [(Unbinding force)_con_−(Unbinding force)_PS_]/(Unbinding force)_Con_; Con, in the absence of PS nanoplastics; PS, in the presence of PS nanoplastics. (b) Force spectra of VEcad-VEcad in the presence of different doses of NaCl. (c) Semi-quantitative analysis of destabilization gain with different doses of NaCl. Data are expressed as mean ± SD (n = 3). One-way ANOVA followed by Dunnett’s multiple comparison tests, \*\*\**P* < 10^−3^.

### E. Molecular dynamics simulations of curvature-match mechanism and ionic strength sensitivity

Silico experiments were also performed to characterize the proposed mechanisms. We employed the first extracellular domain of full-length VEcad (EC1), as the hydrophobic pockets on EC1 are the primary binding-competent fragments, and named their binding complex as EC1-EC1 [54]. PS nanoplastic composed of ten styrene monomers ((C_8_H_8_)_10_), was chosen for studies of both ionic strength sensitivity and curvature matching [Fig. 9(a)].

**FIG 9.**
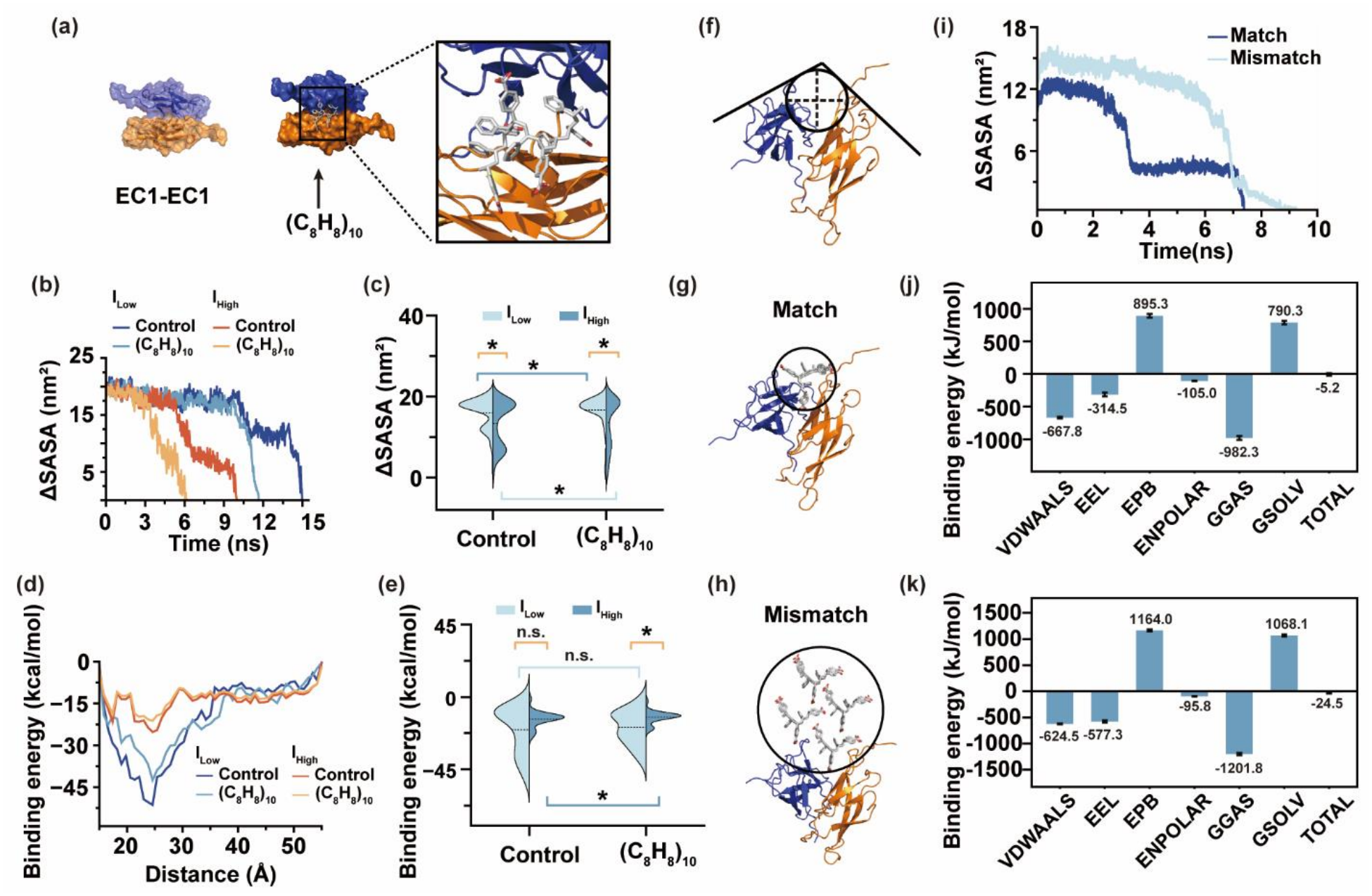
Discrete molecular dynamics (DMD) and steered DMD (sDMD) simulations of EC1-EC1 destabilization induced by PS nanoplastic. (a) Structure of EC1-EC1 bound to (C_8_H_8_)_10_. (b) EC1-EC1 interfacial area calculated from the ΔSASA at four systems. I_low_, low ionic strength solvent; I_High_, high ionic strength solvent. (c) Semi-quantitative analysis of ΔSASA. Data are expressed as mean ± SD (n = 3). Kruskal-Wallis tests followed by Dunn’s multiple comparisons. \**P* < 0.01. Significance bars, orange, the influence of ionic strength; pale blue, I_low_, the influence of PS nanoplastic size in I_low_ solvent; deep blue, I_High_, the influence of PS nanoplastic size in I_High_ solvent. (d) Binding free energy of EC1-EC1 at four systems. (e) Semi-quantitative analysis of binding free energy. Friedman tests followed by Dunn’s multiple comparisons, \**P* < 0.01. Significance bars, orange, the influence of ionic strength; pale blue, I_low_, the influence of PS nanoplastic size in I_low_ solvent; deep blue, I_High_, the influence of PS nanoplastic size in I_High_ solvent. (f) Intrinsic curvature characteristic of the EC1-EC1 interface in the absence of nanoplastics. Black circle marks the recessed pockets formed at the EC1-EC1 interface. (g-h) Match system, the PS nanoplastic curvature matches the EC1-EC1 interface; Mismatch system, the PS nanoplastic curvature mismatches the EC1-EC1 interface. Black circles mark the boundary of the PS-chain cluster. (i) EC1-EC1 interfacial area calculated from the ΔSASA at match and mismatch system. (j-k) Binding free energy of EC1-EC1 at match and mismatch systems, respectively. VDWAALS, vdW energy; EEL, electrostatic energy; EPB, polar solvation energy; ENPOLAR, non-polar solvation energy; GGAS, total gas-phase energy; GSOLV, total solvation energy; TOTAL, total binding energy.

Four systems were set by adjusting two factors: (i) ionic strength of solvent, high (I_High_) or low (I_Low_); (ii) adding (C_8_H_8_)_10_ and without (C_8_H_8_)_10_ taken as control. In discrete molecular dynamics (DMD) simulations, the narrow range mobility fluctuation of individual residues indicated that the EC1-EC1 remained conformational stability; meanwhile, the addition of PS nanoplastic introduced significant differences, suggesting engagements with specific residues (Fig. S6). In subsequent steered DMD (sDMD) simulations of EC1-EC1, we measured the interfacial binding area of EC1-EC1 via solvent-accessible surface area (ΔSASA) [55,56]. The decrease of ΔSASA to zero corresponds to the separation of EC1-EC1. I_High_ solvent induced high probabilities of EC1-EC1 dissociation compared to cadherins in I_Low_ solvent, which aligned with the destabilization role of electrostatic interaction [Figs. 9(b) and 9(c)]. The binding energy difference between I_High_ and I_Low_ groups further highlights the predominant effect of electrostatics in EC1-EC1 dissociation [Figs. 8(d) and 8(e)]. In the verification of the curvature matching mechanism, we first confirmed the intrinsic curvature characteristic of the EC1-EC1 interface [Fig. 9(f)]. Match and mismatch system were constructed by altering the number of chains within the (C_8_H_8_)_10_ cluster [Figs. 9(g), 9(h) and S7). For the match system, ΔSASA value dropped significantly within the 3-4 ns and fell to 0 Å^2^ at approximately 7.5 ns; in contrast, the rapid decline phase for the mismatch system was delayed until the 6-7 ns, with the value approaching 0 Å^2^ around 10 ns [Fig. 9(i)]. The total binding energy between EC1-EC1 in the match system (-5.2 kJ/mol) is higher than that in the mismatch system (-24.5 kJ/mol), indicating a reduction in the binding affinity between EC1-EC1 [Figs. 9(j) and 9(k)]. The curvature of the match system aligns more closely with the topological features of the EC1-EC1 interface, allowing it to penetrate more deeply into the interfacial region. This spatial intrusion disrupts existing interactions, such as the electrostatic network, placing the interface in a relatively energetically unfavorable state. From an energetic perspective, this explains why VEcad-VEcad in match system is more prone to dissociation, as indicated by the ΔSASA value. Taken together, our in silico data corroborated the experimental observations that PS nanoplastics were competent in disrupting cadherin-cadherin association and our simulations further revealed that nanoplastics binding reduced the cadherin-cadherin stability in ionic strength sensitivity and curvature matching manner.

## III. CONCLUSIONS

We developed an elegant system to investigate through which physicochemical properties within the interfacial region influence nanoplastics-induced vascular endothelial cadherins junctions destabilization based on a magnetic sensing platform. We discovered that high ionic strength increased the contact probability between junctions and nanoplastics by compressing the electric double layer and shortening the Debye length; a higher degree of curvature-match provided a larger contact area. Together, these effects promoted more pronounced dissociation of the VEcad-VEcad. Computational analyses further supported this mechanism, underscoring the important contributions of both electrostatic shielding and curvature matching. By complementing macroscopic investigations at the cellular and organ levels, the present work unravels the molecular-level interplay among multiple driving forces that underlie the destabilization of key endothelial adhesion molecules induced by nanoplastics. These findings underscore the biological footprints of nanoplastics and offer valuable guidance for the rational design of bioinert or therapeutic nanomaterials.

## IV. DISCUSSION

Notably, this platform, reports ensemble-averaged dissociation behavior, whereas AFM resolves the dynamics of individual unbinding events. The two techniques therefore provide orthogonal information. Nevertheless, how the protein corona on nanoplastics under real physiological conditions influences VEcad-VEcad stability remains to be determined. Beyond the van der Waals and electrostatic interactions considered here, future studies could extend the Derjaguin-Landau-Verwey-Overbeek theory by incorporating hydrophobic interactions to predict nanomaterials’ fate at complex biological interfaces.

## Supporting information

This SI contains: Figures S1 to S8 and Tables SI to SV.

## ACKNOWLEDGMENTS

This research was supported by grants from National Natural Science Foundation of China (Grant Nos. 22177114, 22377128, 42225503 and 22321004) and Beijing Natural Science Foundation (L234057 and 22JCZXJC00120).

## DATA AVAILABILITY

The data that support the findings of this article are notpublicly available. The data are available from the authorsupon reasonable request.

## APPENDIX A: MATERIALS AND REAGENTS

Construction and purification of biotinylated VEcad-VEcad Fc dimers were finished in MedChemExpress (Shanghai, China). PS 15, PS 40, PS 70, PS 125 nanoplastic were obtained from Beijing Zhongkeleiming Daojin Technology Co., Ltd. (Beijing, China). NaCl, urea, bovine serum albumin (BSA), and CaCl2 were purchased from Sigma-Aldrich (Shanghai, China). PEG spacers (methyl-PEG-Silane and Biotin-PEG-Silane) were purchased from Peking PEG (Beijing, China). Streptavidin and Cy5 NHS ester was obtained from Aladdin (Shanghai, China). Biotin was obtained from J&K Scientific Ltd. (Beijing, China). Dynabeads M-280 Streptavidin and Tris-HCl buffer were purchased from Thermo Fisher Scientific (Shanghai, China). PBS was obtained from Wisent Biotechnology Co., Ltd. (Nanjing, China). Dimethyl sulfoxide (DMSO) was obtained from Concord Technology (Tianjin, China). Glycol-bis-(2-aminoethylether)-N, N, N’, N’-tetraacetic acid (EGTA) was purchased from Leyan (Shanghai, China). TB buffer was purchased from Tiangen Biotech (Beijing, China). The substrate is purchased from Juxing Quartz Technology Co., Ltd. (Lianyungang, China). All other chemical reagents were of analytical reagent grade and used as received without further purification. High-purity deionized water (18.2 MΩ·cm-1) purified with a Millipore System was adopted to prepare all aqueous solutions in this work.

## APPENDIX B: BEAD AGGREGATION ASSAYS

Biological activity of the biotinylated VEcad-VEcad was demonstrated by monitoring the aggregation and disaggregation of VEcad-VEcad-functionalized beads in the presence or absence of calcium ions, respectively. Biotinylated VEcad-VEcad were incubated with Dynabeads M-280 Streptavidin at 4 °C for 30 min and washed 3 times in a 50 mM Tris buffer at pH 7.4 containing 100 mM NaCl, 10 mM KCl, and 0.2% (wt/vol) BSA (buffer TB). The cadherin-coated beads were then incubated with TB buffer containing either 2.5 mM EGTA or 2.5 mM calcium ions for 1 h with constant agitation. Whereas cadherin-coated beads in 2.5 mM calcium ions showed significant bead aggregation, the beads incubated in the 2.5 mM EGTA buffer showed little aggregation, when compared with the control group (Fig. S8).

## APPENDIX C: SAMPLE PREPARATION FOR FORCE MEASUREMENTS

The substrate with a 4-mm central sample well was formed by bonding a quartz plate of identical length, width, and material containing a 4-mm hole using UV-curable adhesive. The substrate surface is hydroxylated by a plasma cleaner for 60 s. The silanization reaction was carried out in DMSO by reacting the hydroxylated surface with a mixture of methyl-PEG-silane and biotin-PEG-silane spacers (PEG, MW 5000 Da) for 15 min at 90 °C (20% w/w). The two PEG spacers were mixed at a 9:1 molar ratio (methyl-PEG-silane: biotin-PEG-silane), so that approximately 10% of the immobilized PEG spacers were biotin-terminated. The PEG spacers were used to increase molecular freedom, and the 9:1 ratio was chosen to spatially isolate the biotin groups and thereby promote monovalent interactions. The resulting substrate surface was then rinsed with the solvent and dried under a stream of nitrogen. Before 0.1mg/ml streptavidin molecules were incubated with these biotins, the substrate was incubated with BSA (20 mg/mL) at room temperature to further reduce nonspecific binding. Subsequently, 100 nM biotinylated VEcad interacted with each other via homophilic interaction in a 2.5 mM CaCl_2_ buffer (20 mM Tris-HCl) for 30 min, and then bound to the streptavidin molecules on the surface. Prior to magnetic probes (Dynabeads M-280 Streptavidin) labeling, the homophilic interaction of VEcad-VEcad was interfered by PS nanoplastics in a 2.5 mM CaCl_2_ buffer (20 mM Tris-HCl) for 30 min, and the substrate surface was rinsed with buffer for 3 times to remove the nanoplastics. After VEcad-VEcad was incubated with streptavidin conjugated magnetic particles for 0.5 h. The sample well was mounted in the holder with its functionalized surface facing outward, away from the rotation axis. The substrate surface was thus oriented perpendicular to the radial direction, so that the centrifugal force acted normal to the functionalized surface and directed away from the substrate, thereby promoting detachment of physically adsorbed probes. Centrifugation was performed for 5 min at each gradient centrifugation speed. For the last steps, the magnetically labeled sample surface was then placed at a fixed point away from the permanent magnet and magnetized for 2 min. All experimental systems were blocked with BSA before exposure to VE cadherin to reduce non-specific adsorption.

## APPENDIX D: DETECTION OF VECAD-VECAD UNBINDING FORCE USING MAGNETIC SENSING PLATFORM

For the unbinding force measurement of VEcad-VEcad, mechanical forces with varying amplitude were applied to the samples by gradually increasing the speed of the centrifuge (Sigma, 3-30 KS), and the magnetic signal was recorded by magnetic sensing platform. The force values are defined as equivalent to the corresponding centrifugal force, *F* = *m* · *ω*^2^ · *r*, where *m* is the buoyant mass of the probe, *ω* is the centrifuge angular velocity, and *r* is the distance of the sample from the rotation center (4.5 cm in this work). The centrifuge time for each speed was 5 min. The error in the magnetic signals in the experiments carried out in this study was usually ±1.5 ∼ 3.5 pT. Each unbinding force was repeated at least three times, with standard deviations less than 5 pN.

## APPENDIX E: VERIFICATION OF DOSE TRIALS USING CY5

The modification of substrate surface and the immobilization of VEcad-VEcad were shown in Sample Preparation for Force Measurements. Cy5 was labeled with VEcad-VEcad via amidation reaction. Then the homophilic interaction of VEcad-VEcad was interfered by PS nanoplastics in a 2.5 mM CaCl_2_ buffer (20 mM Tris-HCl) for 30 min, and the surface was rinsed with buffer for 3 times. The rinsed buffer with Cy5 was collected and the Cy5 intensity was measured in a microplate reader at excitation/ emission wavelength of 649/672 nm.

## APPENDIX F: MD SIMULATIONS AND ANALYSIS

Complexes were initially docked using HDOCK after preprocessing the receptor and ligand. All-atom MD simulations were performed with GROMACS 2025, employing the AMBER ff19SB force field for the protein dimer and GAFF for the polymer ligand. The complex was solvated in a periodic TIP3P water box, neutralized with NaCl, and minimized via the steepest descent method. Following NVT and NPT equilibration with positional restraints on heavy atoms, a 100 ns unrestrained production run was conducted under NPT conditions, using PME for long-range electrostatics and LINCS for bond constraints. Trajectories were saved for subsequent SASA and MM-PBSA analyses.

## APPENDIX G: MODELING OF NANOPLASTIC INDUCED DESTABILIZATION DEGREE OF VECAD-VECAD

We modeled the total free energy of VEcad-VEcad, ΔG, as the sum of a constant favorable binding energy term (−E_bind_) and an unfavorable curvature mismatch penalty (ΔE_mismatch_),

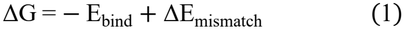

The penalty term *ΔE*_*mismatch*_ is assumed to be proportional to the square of the difference between the nanoplastic curvature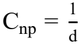, (where d is the nanoplastic diameter) and the intrinsic preferred curvature of VEcad-VEcad (C_pref_),

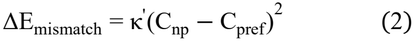

where κ^’^ is a constant encapsulating the mechanical stiffness of the interaction. Defining the dimensionless size-ratio ξ, and optimal size-ratio β,

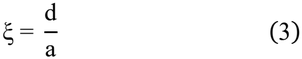

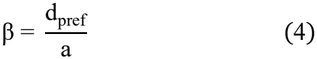

where a is the characteristic size of the VEcad-VEcad, and d_pref_ is the preferred size of nanoplastic corresponds to preferred curvature, Substituting 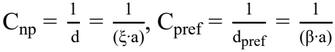 into eq. (2) yields,

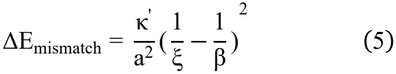

The destabilization degree (*D*_*mod*_) of VEcad-VEcad is defined as the negative of the free energy change, D_mod_ = −ΔG. Substituting eq. (3) and eq. (5) into eq. (1) gives our final model,

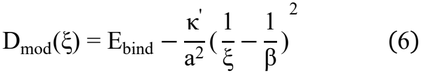

For simplicity, we consolidated the constants into two fitting parameters: the maximum destabilization D_mod, max_ = E_bind_ (when 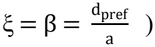 and the mismatch sensitivity 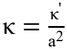 (κ sets the energetic scale of the mismatch penalty; the local sensitivity at the optimum is 2κ/β^4^). Thus, the final equation becomes,

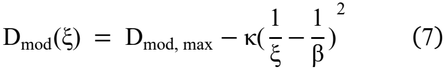

