## Supplementary material for "Molecular mechanisms underlying nanoplastics-induced perturbation of vascular endothelial cadherins junctions via non-covalent interactions": This SI contains: Figures S1 to S8 and Tables SI to SV.


**This SI contains:**
Figures S1 to S9
Tables SI to SV


[†]Contact author: yaoli@iccas.ac.cn

### Supporting Information

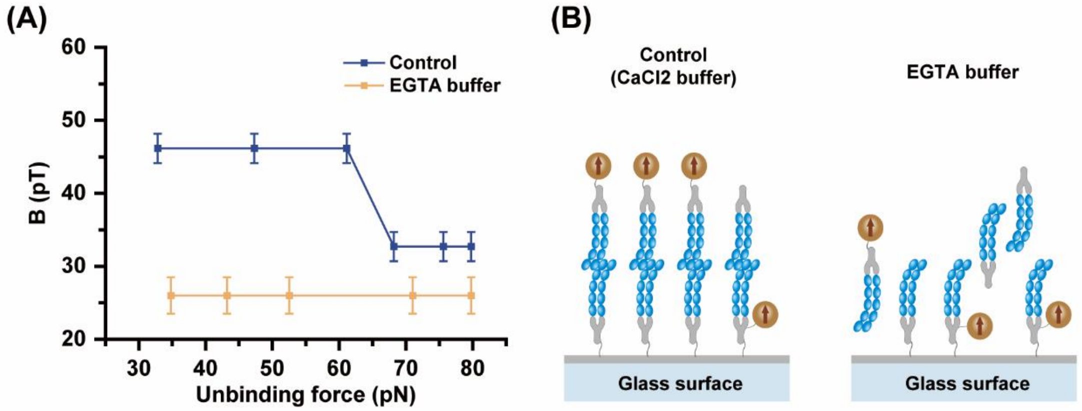


**Figure S1.** Proof of measurement principle. (A) Force spectra in $Ca^{2+}$ and EGTA buffer. (B) Snapshots of binding event in corresponding buffer. The magnetic probe is failed to immobilize on the substrate in the EGTA buffer, which maintained magnetic induction intensity. In $CaCl_2$ buffer, where the decline of magnetic induction intensity occurred between 61 and 68 pN.

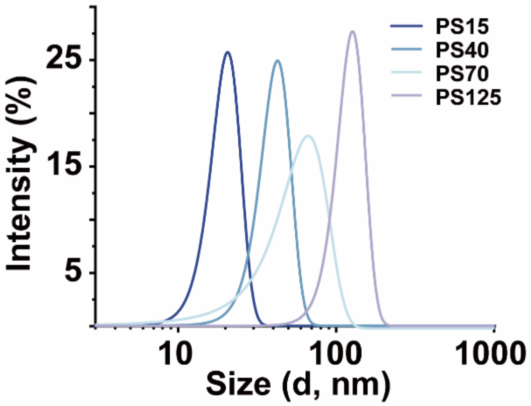


**Figure S2.** Hydrodynamic diameter distribution of PS nanoplastic were observed through dynamic light scattering analysis.

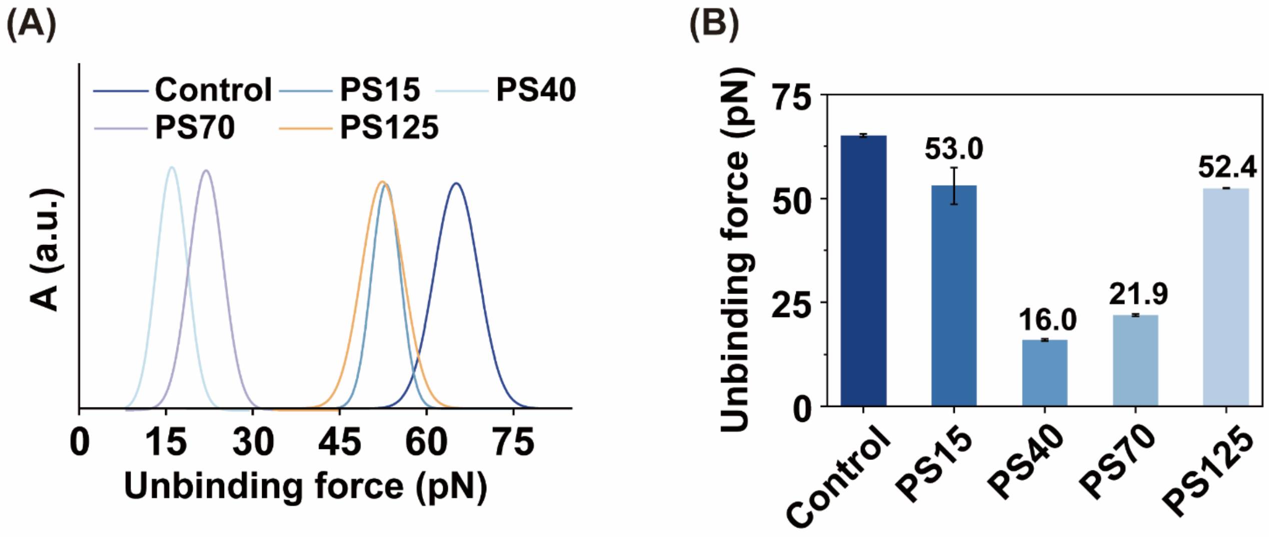


**Figure S3.** (A-B) Force spectra and histogram of VEcad-VEcad in presence of different sized PS nanoplastic.

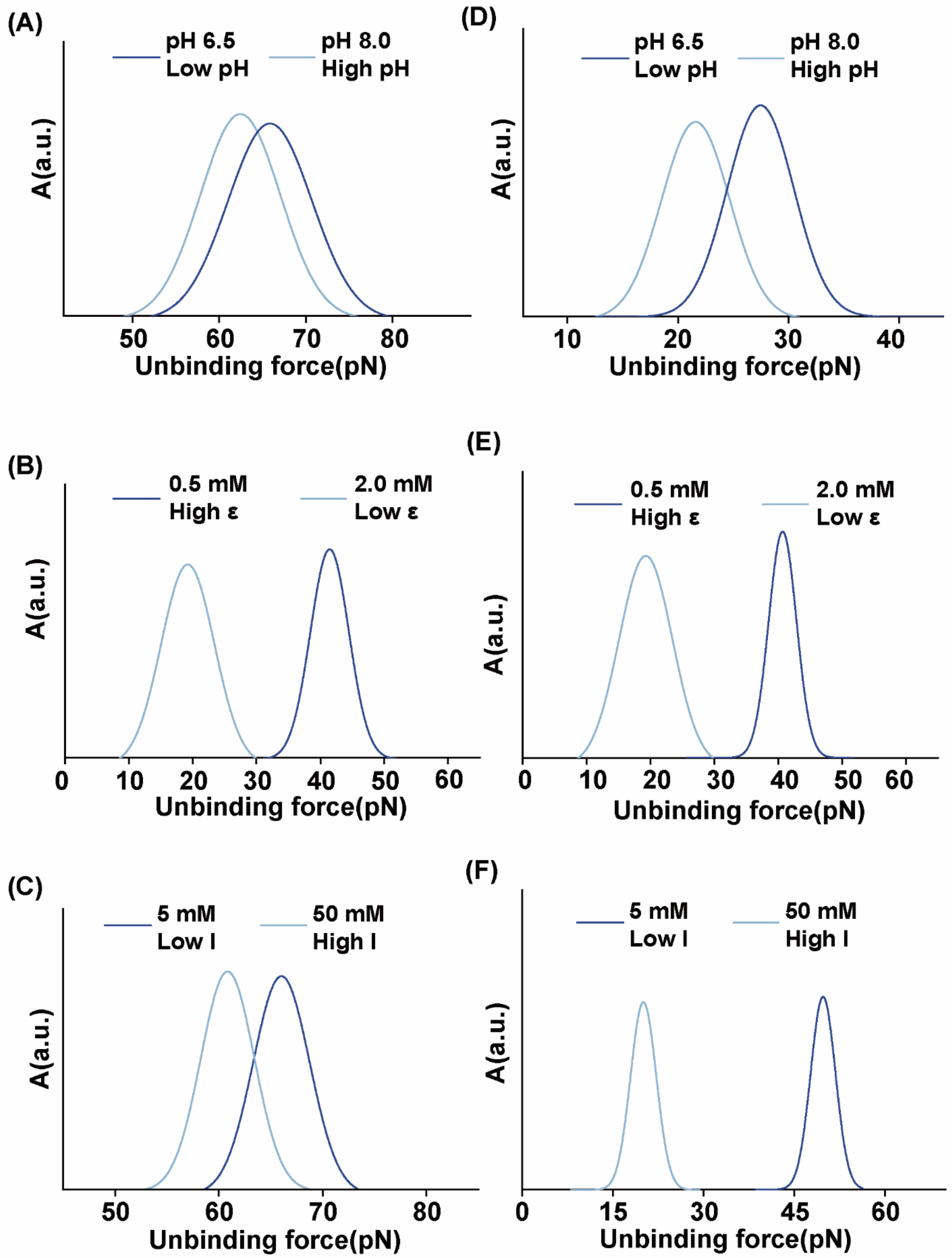


**Figure S4.** (A-C) Force spectra of VEcad-VEcad in different pH, different dosed urea, different dosed NaCl buffer in absence of PS nanoplastic. (D-F) Force spectra of VEcad-VEcad in different pH, different dosed urea, different dosed NaCl buffer in presence of PS nanoplastic.

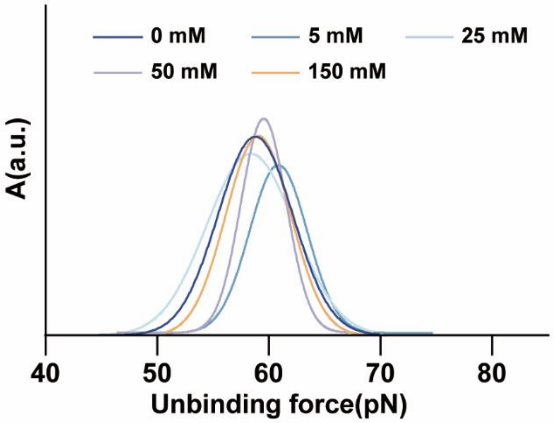


**Figure S6.** Force spectra of VEcad-VEcad in different dosed NaCl buffer in absence of PS nanoplastic..

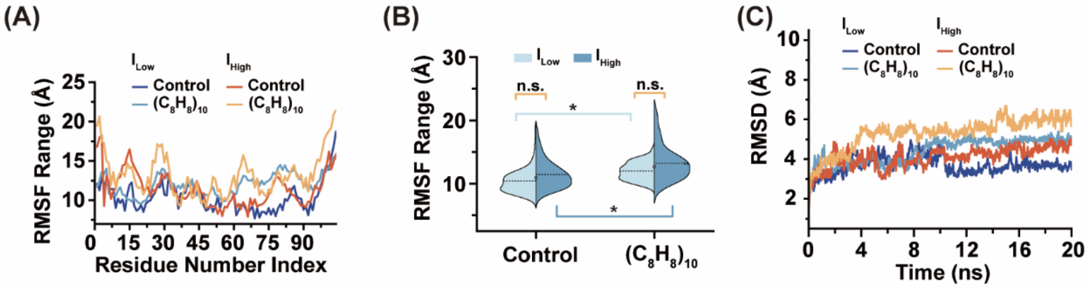


**Figure S7.** (A) Root mean square fluctuation (RMSF) for residues 1-104 of EC1-EC1 at four systems. (B) Semi-quantitative analysis of RMSF. Data are expressed as mean ± SD (n = 3). Friedman tests followed by Dunn's multiple comparisons, $*P < 10^{-3}$. Significance bars, orange, the influence of ionic strength; pale blue, the influence of PS nanoplastic size in $I_{low}$ solvent; deep blue, the influence of PS nanoplastic size in $I_{High}$ solvent. (C) Root mean square deviation (RMSD) value of the EC1-EC1 in four systems.

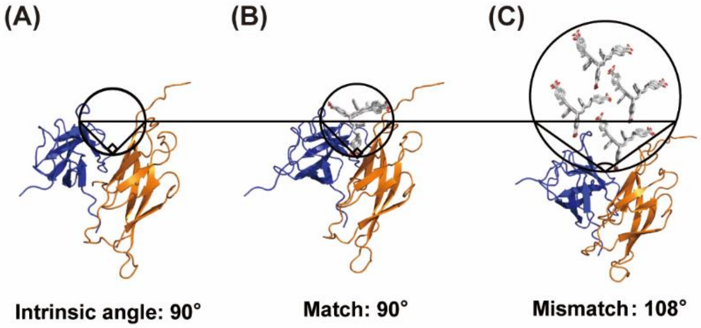


**Figure S8.** Curvature characteristics represented by angles. (A) Intrinsic angle of the EC1-EC1 interface in the absence of nanoplastics is 90°. Black circle marks the recessed pockets formed at the EC1-EC1 interface. (B-C) Match system, the angle of single-PS-chain cluster is 90°, which matches the EC1-EC1 interface; Mismatch system, the angle of four-PS-chain cluster is 108°, which mismatches the EC1-EC1 interface; Black circles mark the boundary of the PS-chain cluster.

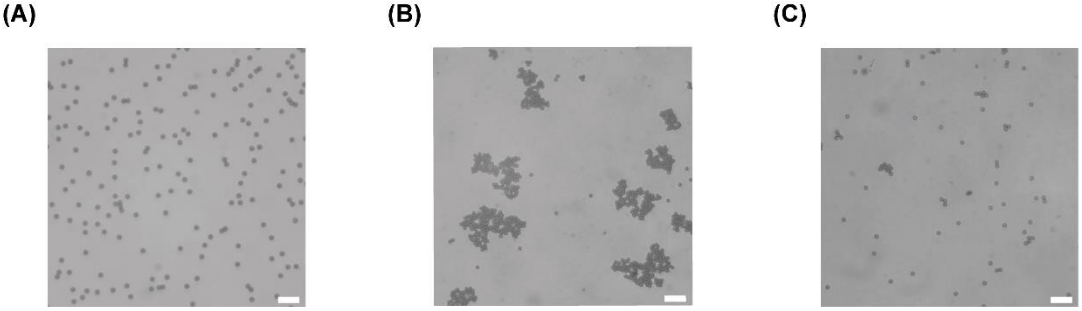


**Figure S9**. Binding reactivity of the VEcad dimers was demonstrated by monitoring the aggregation and disaggregation of VEcad dimers-coated beads observed under a microscope in presence of $Ca^{2+}$ and EGTA, respectively. (A) Uncoated bare beads were well-dispersed. (B) VEcad dimers-coated beads incubated in 2.5 mM $Ca^{2+}$ showed significant bead aggregation, due to the $Ca^{2+}$-stabilized VEcad-VEcad. (C) VEcad dimers-coated beads incubated in the 2.5 mM EGTA buffer showed little aggregation, since $Ca^{2+}$ were chelated by the addition of EGTA. Scale bar, 20 μm.

**TABLE SI.** Parameters of VEcad.

| | |
| --- | --- |
| **Amino acid sequence of VEcad** | AGANPAQRDT HSLLPTHRRQ KRDWIWNQMH IDEEKNTSLP HHVGKIKSSV SRKNAKYLLK<br>GEYVGKVFRV DAETGDVFAI ERLDRENISE YHLTAVIVDK DTGENLETPS SFTIKVHDVN<br>DNWPVFTHRL FNASVPESSA VGTSVISVTA VDADDPTVGD HASVMYQILK GKEYFAIDNS GRIITITKSL<br>DREKQARYEI VVEARDAQGL RGDSGTATVL VTLQDINDNF PFFTQTKYTF VVPEDTRVGT<br>SVGSLFVEDP DEPQNRMTKY SILRGDYQDA FTIETNPAHN EGIIKPMKPL DYEYIQQYSF IVEATDPTID<br>LRYMSPPAGN RAQVIINITD VDEPPIFQQP FYHFQLKENQ KKPLIGTVLA MDPDAARHSI GYSIRRTSDK<br>GQFFRVTKKG DIYNEKELDR EVYPWYNLTV EAKELDSTGT PTGKESIVQV HIEVLDENDN<br>APEFAKPYQP KVCENAVHGQ LVLQISAIDK DITPRNVKFK FILNTENNFT LTDNHDNTAN ITVKYGQFDR<br>EHTKVHFLPV VISDNGMPSR TGTSTLTVAV CKCNEQGEFT FCEDMAAQ<br><br>Number of negatively charged residues (Asp + Glu) / number of positively charged residues (Arg + Lys) / theoretical isoelectric point(pI): 83/62/5.31. |
| **Amino acid sequence（EC1）in DMD** | DWIWN QMHID EEKNT SLPHH VGKIK SSVSR KNAKY LLKGE YVGKV FRVDA ETGDV FAIER<br>LDREN ISEYH LTAVI VDKDT GENLE TPSSF TIKVH DVNDN WPVF |

**TABLE SII.** Summary of hydrodynamic properties of PS nanoplastic with different sizes.

| | PS 15 | PS 40 | PS 70 | PS 125 |
| --- | --- | --- | --- | --- |
| **Size distribution (d.nm)** | 16.4 ± 0.3 | 43.4± 3.0 | 69.8 ± 2.6 | 126.2 ± 1.8 |
| **PDI** | 0.13 ± 0.01 | 0.33 ± 0.11 | 0.25 ± 0.01 | 0.02 ± 0.01 |
| **$\zeta$-potential (mV)** | -33.8 ± 0.8 | -26.5 ± 2.2 | -28.7 ± 1.5 | -26.8 ± 0.8 |

**TABLE SIII.** Summary of hydrodynamic properties of PS nanoplastic in different pH buffer.

| | pH 6.5 | pH 8.0 |
| --- | --- | --- |

| | | |
|---|---|---|
| **Size distribution (d.nm)** | 43.0 ± 1.4 | 43.4 ± 3.0 |
| **PDI** | 0.20 ± 0.20 | 0.33 ± 0.11 |
| **$\zeta$-potential (mV)** | -22.3 ± 1.1 | -26.5 ± 2.2 |

**TABLE SIV.** Summary of hydrodynamic properties of PS nanoplastic in buffer with different urea doses.

| Urea | 0.5 mM | 2.0 mM |
|---|---|---|
| **Size distribution (d.nm)** | 39.1 ± 1.5 | 33.4 ± 2.7 |
| **PDI** | 0.19 ± 0.18 | 0.41 ± 0.12 |
| **$\zeta$-potential (mV)** | -30.8 ± 2.9 | -36.7 ± 0.8 |

**TABLE SV.** Summary of hydrodynamic properties of PS nanoplastic in buffer with different NaCl doses.

| NaCl | 0 mM | 5 mM | 25 mM | 50 mM | 150 mM |
|---|---|---|---|---|---|
| **Size distribution (d.nm)** | 43.4 ± 3.0 | 42.4 ± 2.7 | 31.2 ± 2.0 | 34.4 ± 3.1 | 30.0 ± 3.0 |
| **PDI** | 0.33 ± 0.11 | 0.23 ± 0.14 | 0.25 ± 0.09 | 0.30 ± 0.21 | 0.31 ± 0.06 |
| **$\zeta$-potential (mV)** | -26.5 ± 2.2 | -26.8 ± 0.8 | -20.6 ± 1.5 | -20.6 ± 1.8 | -16.9 ± 3.1 |
